# Prediction, Classification and Clustering of Copepod Community Responses to Heavy Metal Contamination in A Tropical Lake Using Self Organization Maps, Multilayer Perceptron and Naïve Bayes

**DOI:** 10.64898/2026.12.14.773796

**Authors:** George Idemudia Aideyan, John Ovie Olomukoro

## Abstract

Heavy metal contamination of tropical freshwater ecosystems poses global threat to copepod community. This study evaluated the clustering, classification and predictive modalities of heavy metal contamination on copepod community using a multi machine learning modelling approach (Multi-Layer Perceptron (MLP), Self Organization Maps (SOM) and Naïve Bayes). Heavy metal samples and copepod abundances were collected and determined using Atomic Absorption Spectrometer and 55μm Hydrobios plankton net respectively. Copepod specimens were preserved in 4% formalin and identified using standardized taxonomic keys. The study results indicated that concentration of Iron, Lead, Chromium, Zinc and Manganese recorded exceeded WHO permissible limits. Heavy metal pollution index (HPI) was moderate, ranging from 166.24 –199.73, while Heavy metal evaluation index (HEI) and Contamination degree (Cd) reported all stations contamination hotspot. Copepod community comprised 21 species across 6 families and was dominated by Order Calanoida and family Diaptomidae (92.75%). MLP regression performed poorly across all taxa (mean R² = −0.235 ± 0.118; RMSE = 32.922 ± 31.287 ind/L), with SHAP analysis identifying Mn (mean |SHAP| = 12.80) and Pb (7.40) as the primary predictors, accounting for >70% of total feature weight. SOM clustering revealed four ecologically distinct station clusters, with Calanoida and Cyclopoida exhibiting spatial niche partitioning along heavy metal gradients. Naïve Bayes achieved the best classification performance (LOO-CV accuracy = 71.4%), outperforming MLP (LOO-CV = 23.8%) and SOM (LOO-CV = 57.1%), with sub-lethal stress as the dominant predicted class across most metal gradients.

## 1.1 INTRODUCTION

Heavy metal (HM) contamination of tropical freshwater ecosystem represent a global conundrum, driven by poorly regulated urban effluent, agricultural runoffs, high population growth and rapid industrialization [1–7]. These risks associated with HM’s in tropical freshwater remain noticeably higher than contemporary standards and drinking water levels, posing both carcinogenic and non-carcinogenic risks to aquatic biota and humans [8].

Zooplankton communities particularly copepod occupy a pivotal trophic role, regulating nutrient recycling and acting as a pseudo connector between primary producers and higher trophic consumer [9, 10]. Copepods are widely recognized as bioindicators, due to their short generation time, high sensitivity to environmental stressors and differential tolerance to pollution [11–14]. Numerous authors have argued that calanoids copepods, decline markedly under heavy metal stress, and are predominantly associated with oligotrophic and unpolluted conditions, whereas cyclopoid copepods, are comparatively tolerant, tending to dominate heavily impacted systems [15, 16]. This Calanoida to Cyclopoida ratio remains an overlooked indicator used across different freshwater systems. Furthermore, numerous water quality, zooplankton researches and traditional bioassessment studies have relied almost entirely on univariate indices and descriptive community metrics, to describe heavy metal and taxon level copepod relationships. This is a limiting factor as these metrics do not quantify multivariate and multi approach complex based relationships.

Machine learning (ML) tools on the other hand, such as Multilayer Perceptron (MLP), Self Organising Maps (SOM), and probabilistic classifiers like Naïve Bayes (NB) have demonstrated considerable capacity to capture these complex, dynamic ecological relationships in aquatic systems [17–23] yet their integration into copepod specific, heavy metal driven prediction, clustering and classification remains essentially unexplored. Machine learning algorithms have also been applied to predict zooplankton abundance from water quality parameters [24–29], cluster zooplankton assemblages using SOM [18, 22, 30] and classify pollution severity from physicochemical indices using probabilistic models. [31–36].

With global increases in the use of complex multi-compositional machine learning algorithms in aquatic biomonitoring and water quality in the last decade, a sparse application of such approaches has been utilized in studying tropical freshwater systems, particularly, African sited lakes, rivers and streams. Previous studies however, utilizes predominantly descriptive tools and do not incorporate predictive or classification based modelling assessments. As such, little to no study has simultaneously used a tri-algorithm assessment, integrating MLP prediction, SOM clustering, and NB classification in any tropical lake specifically for copepod based community responses to heavy metals. This leaves a critical methodological and biogeographical gap in the literature.

This study addresses that gap by applying an integrated machine learning framework to model the responses of copepod taxa to heavy metals in a tropical freshwater lake. Consequently, three specific objectives were studied: (i) to predict taxon level copepod abundances from heavy metal concentrations using a Multilayer Perceptron regressor (ii) to identify ecologically meaningful pollution driven station clusters using Self Organising Maps and (iii) to classify stations into discrete pollution severity classes using a Naïve Bayes classifier trained on heavy metal concentrations. This study will be helpful in better understanding copepod bioassessment under heavy metal stress in global tropical lakes, offering a replicable integrative assessment for data driven ecological monitoring across regions.

## 2.1 MATERIALS AND METHODS

### 2.1.1 Study area description and sample collection

Obazuwa Lake is a tropical freshwater lake situated in Obazuwa community in Ovia North-East Local Government Area (LGA), Edo State, Nigeria (Figure 1). The lake is approximately located at latitude (6°16’ 10” N - 6°16’ 56” N) and longitude (5°28’ 47” E - 5°30’ 18”E) within the rainforest belt of southern Nigeria, with humid tropical climate characterised by two distinct seasons: a wet season (April–October) and a dry season (November–March) and mean annual rainfall exceeding 1,500 mm [37]. The lake receives inflow from surrounding agricultural runoff, domestic effluents, and storm water. Sampling was conducted across three selected stations (Stations I, II, and III). Station I (5°30’ 18” E - 6°16’ 10” N) served as a reference site, Station II and III (5°28’ 48” E - 6°16’ 54” N and 5°28’ 47” E - 6°16’ 56” N respectively) were close to areas of domestic and semi-industrial waste discharge, particularly waste from local cassava mills and its processing. Most of the domestic houses also doubles as mills and processing units for the indigenous farmers. Water collection and zooplankton sampling were carried out monthly between May and November.

**Figure 1:**
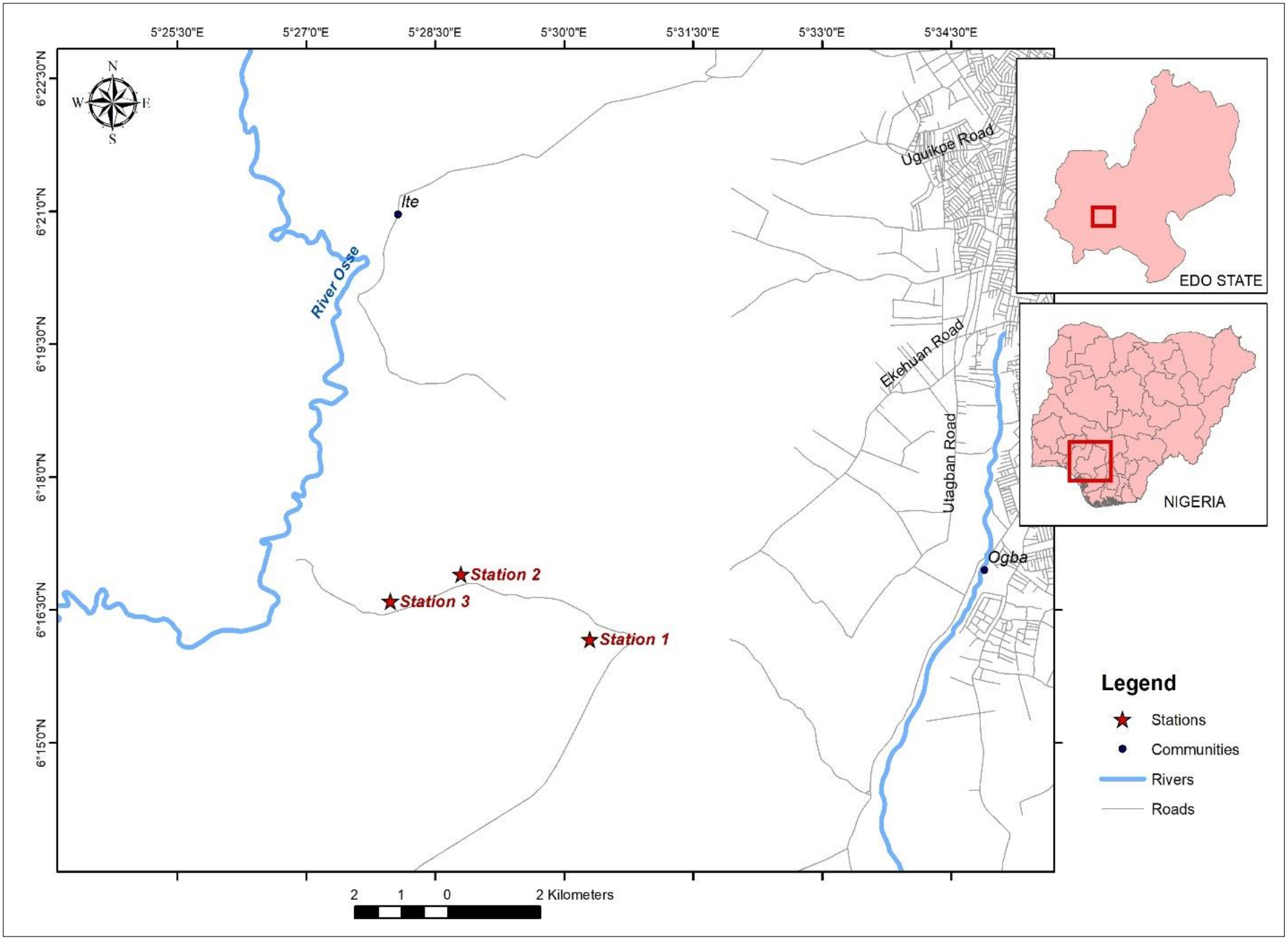
Map of Obazuwa Lake, Edo State, Nigeria, showing the three sampling stations selected for the study.

**Figure 2:**
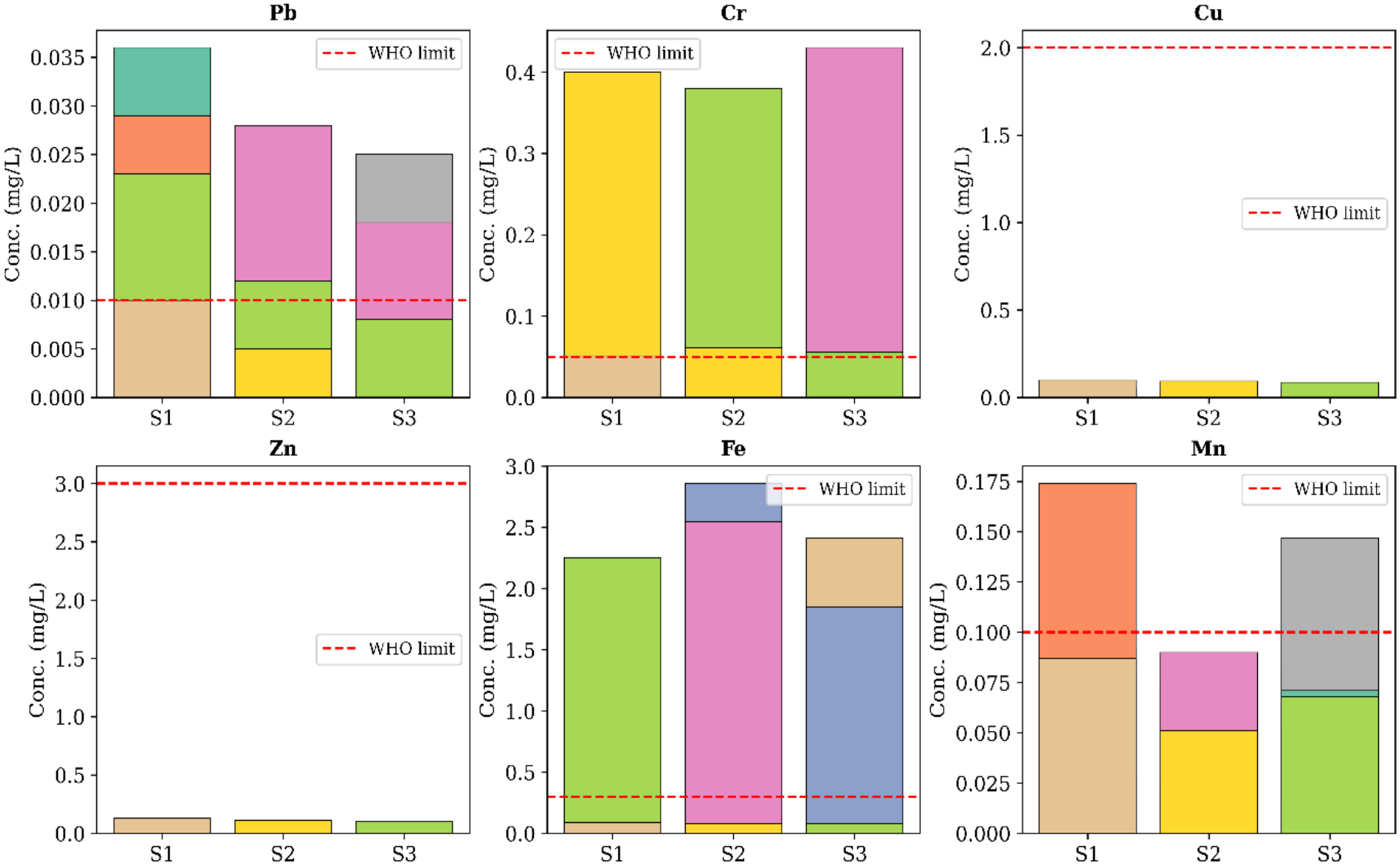
Heavy metal distribution across stations showing exceedance of WHO guideline. Note: Dashed red lines = WHO guideline limit

### 2.1.2 Copepod collection and identification

Zooplankton samples were collected monthly from each of the sampling stations, between May and November following sampling procedures described by Imoobe and Adeyinka [38] and Imoobe and Koye [39]. Qualitative and quantitative samples were collected by towing a 55 μm mesh Hydrobios plankton net with a detachable base collector vertically and horizontally below the water surface for about five minutes. The concentrated zooplankton retained in the base collector were carefully transferred into labelled 250 mL polyethylene sample bottles. All zooplankton samples were immediately fixed and preserved in 4% formalin solution (v/v) in the field, following standard practice [38, 40]. In the laboratory, zooplankton sorting and counting was performed using the drop-count method under a compound microscope (×100 magnification). A wide-mouthed Pasteur pipette was used to withdraw 1 mL aliquots, which were placed on a Sedgwick-Rafter counting chamber, and five sub-samples were counted from each preserved sample. Mean abundance was expressed as individuals per litre (ind./L) and corrected for the volume of water filtered.

Copepod specimens were identified to the lowest possible taxonomic level (species) using a combination of widely accepted identification guides, for tropical African and Nigerian freshwater ecosystems [41–44]. Three copepod orders were investigated: Cyclopoida, Calanoida, and Harpacticoida. All identifications were performed under a compound microscope (Amscope T69OC-PL model) at magnifications of (4x, 10x and 25x).

### 2.1.3 Heavy Metal Analysis

Surface water samples for heavy metal analysis were also collected monthly alongside copepod samples. Water samples were collected in pre-cleaned, acid-washed 1-litre polyethylene bottles from approximately 20 cm below the water surface, following the procedures outlined by the American Public Health Association [45] Samples were immediately acidified to pH < 2 by the addition of concentrated HNO_3_ to prevent metal precipitation and adsorption onto container walls, and stored at 4°C until analysis. Trace metal digestion was carried out in at the National Centre for Energy and Environment (NCEE) laboratory using a concentrated acid digestion procedure. Aliquots of 100 mL of each water sample were digested using a mixture of concentrated HNO_3_ and HClO_4_ in a ratio of 4:1 at 90°C on a hot plate until complete digestion. The digested solutions were allowed to cool, filtered through Whatman No. 1 filter paper, and made up to known volumes with deionised water prior to analysis. Concentrations of selected heavy metals: lead (Pb), iron (Fe), chromium (Cr), copper (Cu), zinc (Zn) and manganese (Mn) were determined using Atomic Absorption Spectroscopy (Philips model PU 9100). The AAS was calibrated with certified standard solutions at each run. Analytical blanks, reagent blanks, and duplicate samples were included with every batch to monitor precision and to detect possible contamination. Results were reported in micrograms per litre (μg/L). All quality control criteria conformed APHA [45] and Nigerian Standard for Drinking Water Quality (NSDWQ) guidelines [46]

### 2.1.4 Data Preparation and Preprocessing

The dataset used for modelling comprised monthly observations from three sampling stations collected over the seven-month sampling period (May to November), totalling 21 sample-by-station data records. Each record contained heavy metal concentration values (Pb, Fe, Cr, Cu, Zn, Mn, expressed in mg/L) as predictor variables, and copepod taxon-specific abundance data (ind./L) as response variables. Pairwise imputation was not employed as no missing values were recorded. Outlier detection was performed using the interquartile range (IQR) method and Grubbs’ test at α = 0.05. Identified outliers were reviewed manually and retained unless attributable to clear procedural error. For Self-Organizing Map (SOM) and Multilayer Perceptron (MLP), all predictor and response variables were normalised to a [0, 1] range using Min-Max scaling to ensure equal contribution of features with differing measurement units and magnitudes. Data for Gaussian Naïve Bayes classifier, were standardised using Z-score normalisation (mean = 0, standard deviation = 1) while classification tasks (Naïve Bayes and MLP classification), community response labels were defined by K-means clustering (k = 4) applied to the raw copepod community matrix, making a total of four ecologically interpretable classes.

### 2.2 Machine Learning Models

#### 2.2.1 Multilayer Perceptron (MLP) Prediction

Multilayer Perceptron (MLP) was used as a supervised feed-forward artificial neural network for two modelling objectives: (i) as a regressor to predict taxon-specific copepod abundances from heavy metal and (ii) as classifier to classify community stress class. MLPs have been widely validated for predicting zooplankton and community responses to environmental stressors in tropical water bodies [47, 48]. Regression performance was evaluated using Root Mean Square Error (RMSE), Mean Absolute Error (MAE), and the coefficient of determination (R²). Classification performance was evaluated using overall accuracy, precision, recall, F1-score (macro-averaged), and the area under the receiver operating characteristic curve (ROC-AUC).

#### 2.2.2 Self-Organizing Maps (SOM) Unsupervised Clustering

Self-Organizing Maps [49] were used to perform unsupervised clustering of copepod community in relation to heavy metal concentrations. SOMs are a class of artificial neural networks that project high-dimensional input data onto a low-dimensional (typically 2D) grid of neurons through competitive learning, preserving the topological structure of the input space [50]. A rectangular SOM grid (5×5 neurons) was trained on the combined dataset of heavy metal concentrations and copepod taxon abundances (normalised). Results were visualised using unified distance matrix (U-matrix) heat maps, component planes for each heavy metal and copepod taxon, and hit maps showing the distribution of observations across SOM nodes.

#### 2.2.3 Naïve Bayes Classification

A Gaussian Naïve Bayes (GNB) classifier was applied to predict discrete copepod community stress classes from heavy metal concentration data. The Naïve Bayes framework applies Bayes’ theorem under the assumption of conditional independence among predictors given the class label, estimating posterior class probabilities from Gaussian likelihood distributions fitted to each feature per class [51]. For each heavy metal predictor and each class, the mean and variance of the Gaussian distribution were estimated from training data using maximum likelihood. Model performance was assessed via confusion matrix, classification accuracy, weighted precision and recall, macro F1-score, and Cohen’s Kappa coefficient (κ).

#### 2.2.4 Model Validation Strategy

Given the relatively small sample size (n = 21 station-month combinations), a three-staged validation strategy was employed to ensure robust and unbiased performance estimation: (1) Holdout split, (2) Leave-One-Out Cross-Validation (LOO-CV), and (3) 5-Fold Cross-Validation. For the primary holdout evaluation, data were partitioned into a training set (80%; n ≈ 17) and a test set (20%; n ≈ 4), with division by stress class applied for classification tasks to maintain class proportionality across splits. LOO-CV was additionally applied to all three models, whereby each observation was held out as the sole test while the model was trained on the remaining n−1 samples. 5-fold cross-validation was applied across both classification and regression tasks. The dataset was divided into five equal folds, with model training and evaluation repeated five times such that each fold served once as the validation set. Mean and standard deviation of performance metrics were reported across the five folds to determine model stability (α = 0.05). Model classification performance was compared statistically and visualized with confusion matrices of MLP and Naïve Bayes.

#### 2.2.5 Feature Importance and Model Interpretability

To identify which heavy metals most strongly predicted copepod community responses, post-hoc feature importance analyses were conducted for each model. For the MLP, permutation importance was computed by randomly shuffling each predictor variable independently and measuring the resulting decrease in model performance (RMSE for regression; accuracy for classification), averaged over 100 permutations. In addition, SHapley Additive exPlanations [52, 53] were calculated for the MLP providing both feature rankings and local (sample-level) explanations of model predictions. For the Naïve Bayes classifier, class-conditional likelihood distributions (mean and variance per class per metal) were used to identify which metals exhibited the better separation between stress classes. For the SOM, component planes were examined visually, and the correlation between each metal’s component plane and the copepod taxon planes was quantified using the Spearman rank correlation coefficient.

### 2.3 Statistical Analyses

One-way Analysis of Variance (ANOVA) followed by Tukey’s HSD post-hoc test was used to assess significant differences in heavy metal concentrations and copepod abundances among the three stations, with Kruskal-Wallis non-parametric tests applied where normality was violated (Shapiro-Wilk, p < 0.05). All statistical analyses and machine learning computation and visualizations were executed in Python 3.14.

### 2.4 Ethics Statement

This study did not involve human subjects, vertebrate animals, or endangered species. No ethics committee approval was required. Field sampling was conducted with permission from the relevant local authorities.

## 3.1 RESULTS

### 3.1.1 Heavy Metal Quality

Non-significant variability in heavy metal characteristics were observed (Table 1) in the study, with the exception of Chromium which showed statistical differences (p > 0.05). The study recorded increases in averaged heavy metal concentration, with the exception of lead and chromium which increased slightly (Table 1).

**Table 1:** Descriptive statistics of Heavy Metals across sampling stations and months.

| Station | Fe | Pb | Mn | Zn | Cu | Cr |
|---|---|---|---|---|---|---|
| S1 | 1.329 ± 0.902 | 0.021 ± 0.010 | 0.090 ± 0.043 | 0.083 ± 0.028 | 0.055 ± 0.024 | 0.089 ± 0.137 |
| S2 | 1.510 ± 1.136 | 0.017 ± 0.008 | 0.061 ± 0.028 | 0.078 ± 0.025 | 0.053 ± 0.025 | 0.087 ± 0.130 |
| S3 | 1.106 ± 0.896 | 0.017 ± 0.006 | 0.072 ± 0.039 | 0.071 ± 0.016 | 0.046 ± 0.023 | 0.087 ± 0.152 |
| Month |  |  |  |  |  |  |
| May | 2.274 ± 0.160 | 0.025 ± 0.010 | 0.084 ± 0.007 | 0.0713 ± 0.006 | 0.053 ± 0.005 | 0.026 ± 0.010 |
| Jun | 1.483 ± 0.110 | 0.024 ± 0.005 | 0.117 ± 0.078 | 0.076 ± 0.010 | 0.044 ± 0.007 | 0.031 ± 0.004 |
| Jul | 1.170 ± 0.497 | 0.018 ± 0.004 | 0.073 ± 0.005 | 0.066 ± 0.007 | 0.049 ± 0.006 | 0.027 ± 0.004 |
| Aug | 1.925 ± 0.834 | 0.019 ± 0.005 | 0.080 ± 0.013 | 0.0787 ± 0.009 | 0.051 ± 0.009 | 0.031 ± 0.007 |
| Sep | 2.218 ± 0.350 | 0.022 ± 0.007 | 0.076 ± 0.021 | 0.091 ± 0.017 | 0.056 ± 0.007 | 0.042 ± 0.009 |
| Oct | 0.053 ± 0.0089 | 0.0127 ± 0.005 | 0.022 ± 0.005 | 0.043 ± 0.010 | 0.013 ± 0.005 | 0.403 ± 0.025 |
| Nov | 0.082 ± 0.004 | 0.008 ± 0.003 | 0.069 ± 0.018 | 0.115 ± 0.013 | 0.093 ± 0.007 | 0.056 ± 0.005 |

Fe declined at the early onsets of rains between the months of (May-June) but increased during the transitional month of August and September. Fe also experienced its lowest levels as the rains came to its abrupt end in October and November. Iron concentration also increased in the months of August and September. Lead and Zinc on the other hand maintained a fairly stable concentration level, with occasional ups and down. Additionally, a sharp decline in Cu, Mn and Zn was noticeable in October similar to results obtained for Fe. Inversely, Chromium peaked in November and recorded its least concentration in October. Furthermore, all heavy metals at all stations analyzed with the exception of Cu and Zn exceeded WHO standard permissible limits (Figure 1).

### 3.1.2 Heavy metal pollution indices

Three pollution indices (HPI, HEI, CD) were used to ascertain the pollution threshold and contamination levels of the lake. The results were interpreted using the classification established by Edet and Offiong [56] and Prasad and Bose [57]. These results are presented in Table 2. All three pollution indices revealed consistent spatial contamination of the lake, with station 1 recording the highest values across all indices and station 3 the lowest (Table 2). Mean HPI concentration from all three stations ranged between (166.24 – 199.73), exceeding the acceptable threshold for drinking water (100 < HPI < 200) [57]. The study’s HPI values classified all stations as highly heavy metal polluted zones. HPI values also exhibited considerable monthly variability remaining above the acceptable limits with the exception of November (HPI = 79.67). HEI contamination reports across all months revealed low contamination across all stations. HEI values ranged from 7.88 (S3) to 9.25 (S1), and were within the low pollution limits (HEI < 10) [56]. Station S3 recorded the lowest HEI value, indicated that this station was the least deviated station while S1 was the most deviated station from the acceptable threshold. Also, we reported the months May (11.49) and September (11.25) as months that are medium polluted, while other months were low contaminated. On the other hand, the Degree of contamination (Cd) straddled between low and borderline contamination (i.e slightly above or equal to the threshold). Stations 1 and 2 was generally accepted as high contamination hotspots unsuitable for domestic or drinking use whereas station 3 was low. Although these values remain within low numerical concentration (CD < 10), we opined that S1 and S2 was unsafe for direct consumption.

**Table 2:** Spatial and Temporal summary of pollution indices (HEI, HPI, CD) and pollution classification.

|  | **HEI** |  | **HPI** |  | **CD** |  |
|  | **Value** | **Class** | **Value** | **Class** | **Value** | **Class** |
|---|---|---|---|---|---|---|
| **Station** |  |  |  |  |  |  |
| S1 | 9.25 | Low | 199.73 | High | 3.25 | High |
| S2 | 9.17 | Low | 171.93 | High | 3.17 | High |
| S3 | 7.88 | Low | 166.24 | High | 1.88 | Low |
| **Month** |  |  |  |  |  |  |
| May | 11.49 | Medium | 219.12 | High | 5.49 | High |
| June | 9.20 | Low | 211.50 | High | 3.20 | High |
| July | 7.01 | Low | 157.33 | High | 1.01 | Low |
| August | 9.75 | Low | 170.27 | High | 3.75 | High |
| September | 11.25 | Medium | 200.48 | High | 5.25 | High |
| October | 9.75 | Low | 216.74 | High | 3.75 | High |
| November | 2.93 | Low | 79.67 | Medium | −3.07 | Negative/low |

Note: HEI classifications: Low < 10, Medium 10–20, High > 20. HPI critical limit for drinking water = 100 (High ≥ 30; (Prasad and Bose, 2001). CD classifications: Low < 1, Medium 1–3, High > 3; critical limit ≤ 3 (Edet and Offiong, 2002).

### 3.1.3 Composition, Abundance and dominance of Copepod species

The copepod community of Obazuwa lake displayed both spatial and temporal variability in composition, abundance and dominance (Table 3). The community was represented by 21 species belonging to 14 genera and 6 families, representatives of order Calanoida (6 species), Cyclopoida (14 species) and Harpacticoida (1 species) (Table 3). The individual density of copepods recorded showed that Order Calanoida (3238 individuals) was invariably the most abundant group, followed by Cyclopoida (224 individuals). Calanoids also represented the dominant taxonomic group (93.4%) whereas the least abundant group were the Harpacticoids (<0.2%). The total copepod composition was dominated by Family Diaptomidae (92.62%), followed by Subfamilies Cyclopinae and Eucyclopinae (4.27 and 1.90%) respectively. Other families recorded negligible abundance (percentage abundance < 1%). Maximum copepod population density was observed between August and September (Table 3). There were no-significant differences in taxonomic groups recoded. These taxa aggregated preferentially in August (35.99%) and September respectively (35.33%), while May, October and November recorded comparatively lower copepod occurrence (12.32%, 4.85% and 6.23% respectively). However, the onset of major downpours during the months of June and July recorded the least copepod abundance (0.23% and 5.05% respectively) and composition. (Table 3). Calanoid **/**Cyclopoid ratio was very high (13.55:1). Among the copepods, the most abundant species included *Eudiaptomus gracilis* (35.68%)*, Tropodiaptomus incognitus* (26.97%) *and Thermodiaptomus galebi* (25.12%). While the most abundant cyclopoids included *Eucyclops serratulus* (1.27%)*, Tropocyclops prasinus* (1.12%)*, Microcyclops rubellus* (1.27%)*, Thermocyclops neglectus* (0.92%).

**Table 3:** Monthly Abundance, Total counts and relative composition of copepod taxa.

| **COPEPODA TAXA** | **May** | **Jun** | **Jul** | **Aug** | **Sep** | **Oct** | **Nov** | **TA** | **% RC** |
|---|---|---|---|---|---|---|---|---|---|
| **Cyclopinae** | **2** | **0** | **92** | **12** | **6** | **12** | **24** | **148** | **4.27** |
| *Cryptocyclops bicolor* | 0 | 0 | 1 | 4 | 1 | 0 | 0 | 6 |  |
| *Microcyclops rubellus* | 0 | 0 | 36 | 0 | 0 | 1 | 7 | 44 |  |
| *Microcyclops varicans* | 0 | 0 | 3 | 2 | 0 | 0 | 0 | 5 |  |
| *Mesocyclops leuckarti* | 0 | 0 | 13 | 3 | 0 | 0 | 8 | 24 |  |
| *Metacyclops minutus* | 0 | 0 | 19 | 2 | 0 | 4 | 2 | 27 |  |
| *Thermocyclops crassus* | 0 | 0 | 1 | 1 | 0 | 4 | 2 | 8 |  |
| *Thermocyclops neglectus* | 2 | 0 | 17 | 0 | 5 | 3 | 5 | 32 |  |
| **Eucyclopinae** | **0** | **0** | **33** | **`20** | **12** | **4** | **17** | **66** | **1.90** |
| *Eucyclops serratulus* | 0 | 0 | 21 | 11 | 3 | 0 | 9 | 44 |  |
| *Tropocyclops prasinus* | 0 | 0 | 10 | 9 | 9 | 4 | 7 | 39 |  |
| *Ectocyclops phaleratus* | 0 | 0 | 1 | 0 | 0 | 0 | 0 | 1 |  |
| *Eucyclops agiloides* | 0 | 0 | 1 | 0 | 0 | 0 | 0 | 1 |  |
| *Tropocyclops extensus* | 0 | 0 | 0 | 0 | 0 | 0 | 1 | 1 |  |
| **Halicyclopidae** | **0** | **0** | **5** | **0** | **1** | **0** | **2** | **8** | **0.23** |
| *Halicyclops troglodytes* | 0 | 0 | 5 | 0 | 1 | 0 | 2 | 8 |  |
| **Ergasilidae** | **0** | **0** | **0** | **0** | **1** | **0** | **1** | **2** | **0.06** |
| *Ergasilus sp.* | 0 | 0 | 0 | 0 | 1 | 0 | 1 | 2 |  |
| **Aetideidae** | **0** | **0** | **1** | **21** | **5** | **0** | **0** | **27** | **0.78** |
| *Senecella calanoides* | 0 | 0 | 1 | 21 | 5 | 0 | 0 | 27 |  |
| **Diatomidae** | **425** | **8** | **44** | **1211** | **1200** | **152** | **171** | **3211** | **92.62** |
| *Eudiaptomus gracilis* | 208 | 2 | 23 | 322 | 591 | 46 | 45 | 1237 |  |
| *Tropodiaptomus incognitus* | 56 | 0 | 6 | 506 | 290 | 30 | 47 | 935 |  |
| *Tropodiaptomus processifer* | 23 | 4 | 0 | 47 | 1 | 26 | 14 | 115 |  |
| *Thermodiaptomus galebi* | 137 | 2 | 12 | 316 | 318 | 41 | 45 | 871 |  |
| *Thermodiaptomus yabensis* | 1 | 0 | 3 | 20 | 0 | 9 | 20 | 53 |  |
| **Canthocamptidae** |  |  |  |  |  |  |  |  |  |
| Bryocamptus birsteini | 0 | 0 | 0 | 4 | 0 | 0 | 1 | 5 | **0.14** |
| **TOTAL** | **427** | **8** | **175** | **1248** | **1225** | **168** | **216** | **3467** |  |

Note: TA = Total Abundance, %RA = Percentage Relative Composition

### 3.2 MLP Predictive Model Performance

#### 3.2.1 Family and Order Level R², RMSE, MAE

The test partitioned MLP regressor achieved very weak predictive performance across the majority of copepod families and orders (Table 4). Mean R² across all 6 family’s taxa was - 0.235 ± 0.118, mean RMSE (32.922 ± 31.287 ind/L), and mean MAE (19.583 ± 18.524 ind/L). Negative R² values across all taxa indicated that the MLP model underperformed relative to constant baseline model (mean predictor) (Table 4).

**Table 4:**
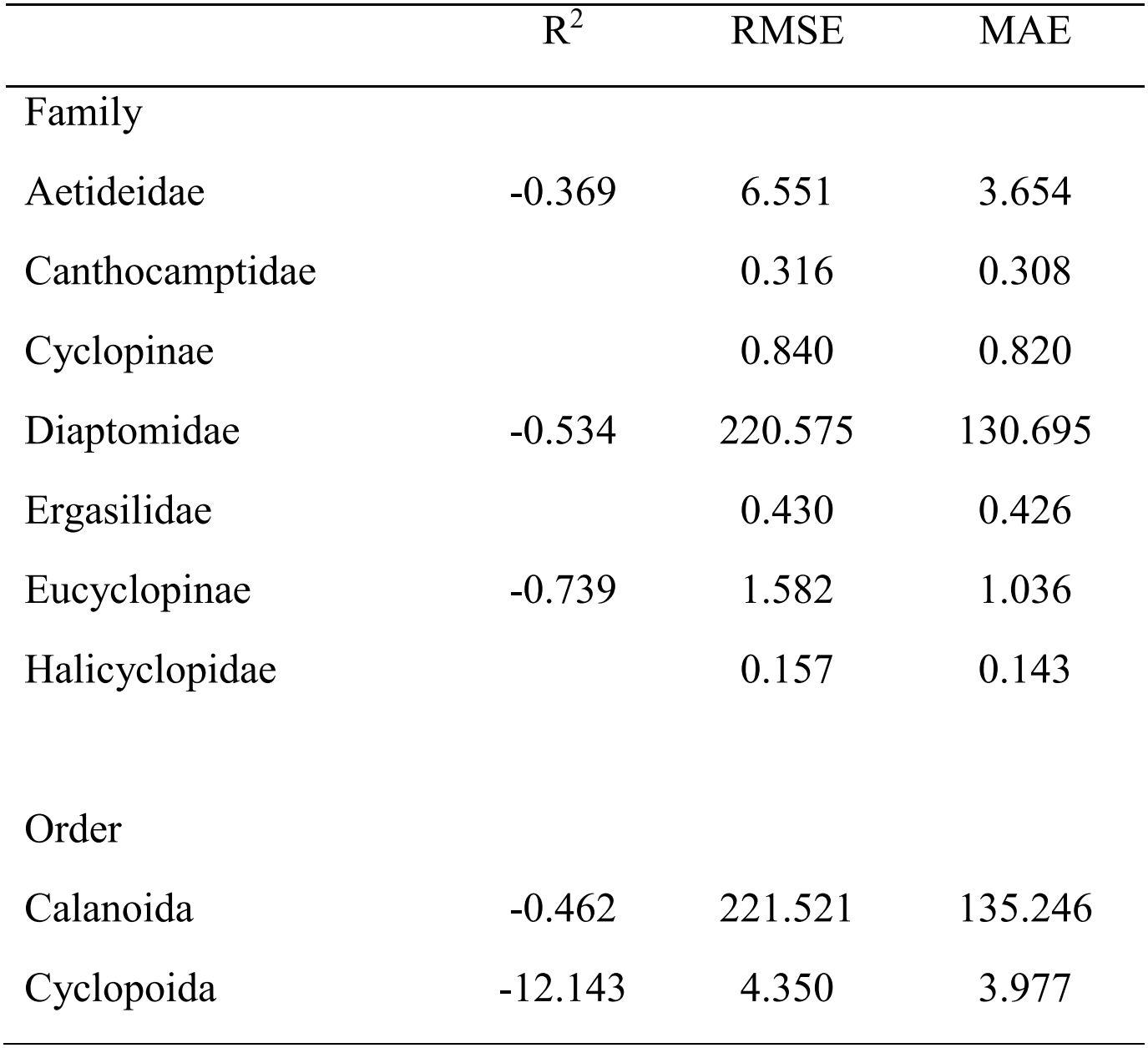
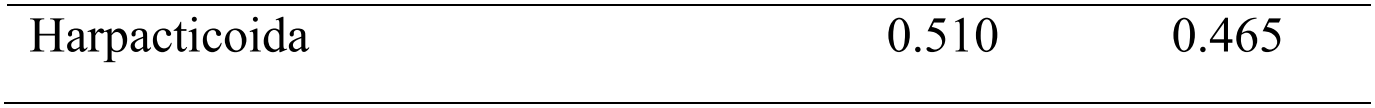
MLP Model Performance metrics (R^2^, RMSE, MAE) for copepod Family and Order.

#### 3.2.2 Heavy metal SHAP predictor importance

SHAP feature importance identified Mn (mean |SHAP| = 12.80) and Pb (mean |SHAP| = 7.40) as the dominant drivers of variability in copepod abundance recorded in the study, cumulatively accounting for over 70% of the total mean absolute SHAP weight across all taxa (Figure 3). Fe ranked third (mean |SHAP| = 1.76), followed by Zn (1.40). ± 0.04), Cu (1.26) and Zn (1.05).

**Figure 3:**
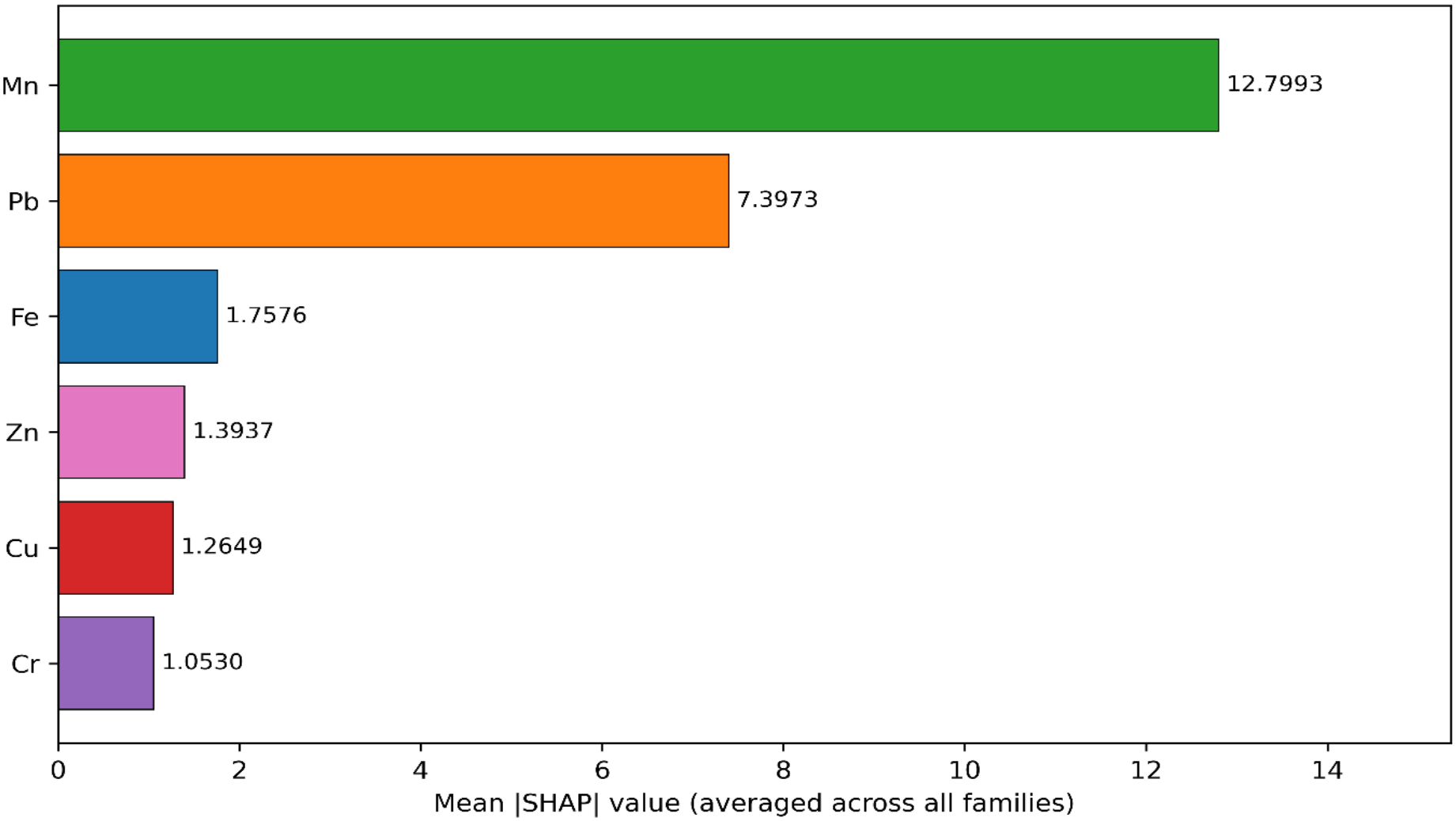
Mean SHAP Feature Predictor Importance for Copepod Families

#### 3.2.3 Training and validation loss convergence

Training and validation loss curves (MSE) for the MLP model was evaluated at both order and family-level (Figure 4). Both loss curves were monitored over 500 training epochs. The order loss curves The order curve which exhibited an initial loss magnitude (> 10,000), followed a sigmoidal descent and subsequent steep inflection between epochs 50 and 150 after which the loss transitioned into an asymptotic plateau as it approached the near zero value (epoch 500). On the other hand, the family loss curve showed qualitative analogue comparative to the order loss curve, and despite having a lower initial loss magnitude (<4000), the former indicated a more effective encoding of the MLP network.

**Figure 4:**
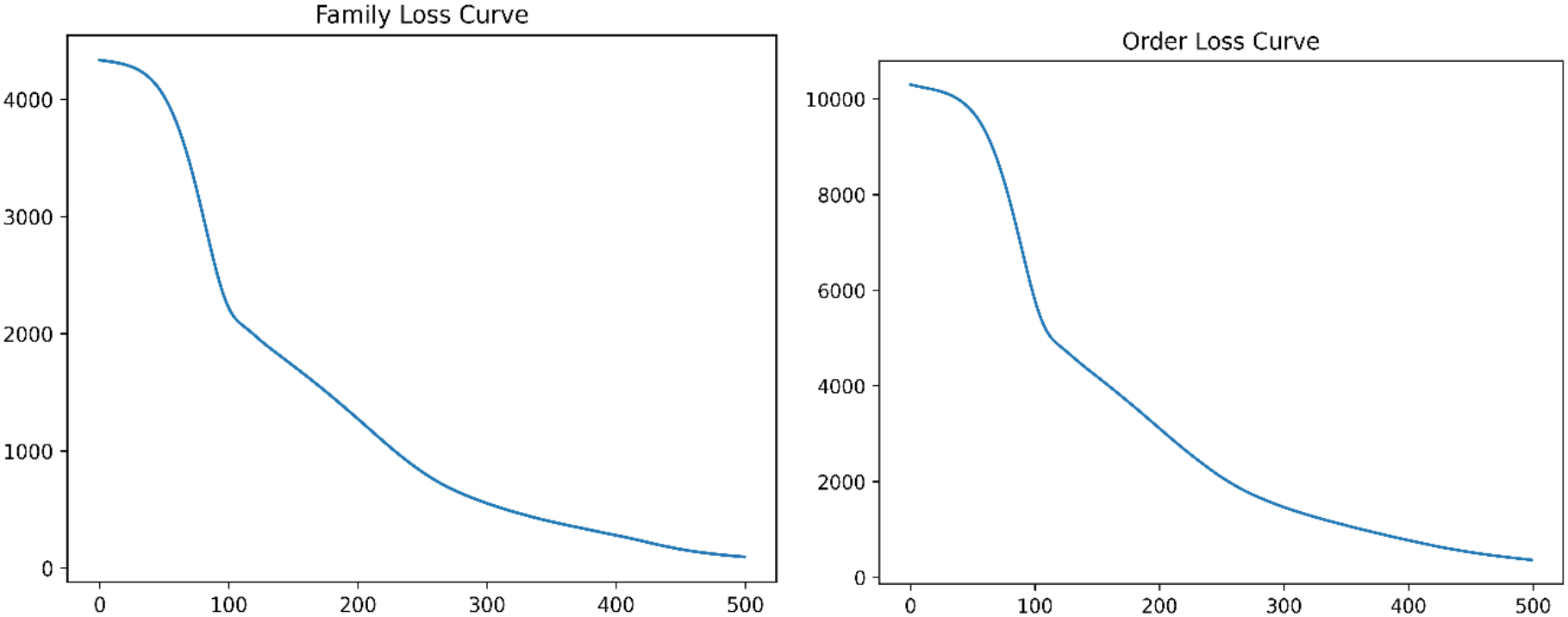
MLP training loss curves for (a) copepod family (b) and Order prediction models

### 3.3 SOM Topology and Station Clustering

#### 3.3.1 U-Matrix Structure and K-Means Cluster Partitioning

The unified distance matrix (U-Matrix) revealed clear distance boundaries with ecologically dissimilar zones (Figure 5). The lighter zones indicated nodes whose weight vectors are closely similar to their neighbours. In contrast, the darkest regions, indicated sharp ecological discontinuities. On the other hand, K-means partitioning (k = 4) identified four ecologically station clusters (Figure 5). Cluster 1 represented S1-June and S3-June. Cluster 2 was the most spatially extensive cluster, recording multiple stations including: S2-May, S3-May, S2-June, S2-September, and S3-August. Cluster 3 grouped stations S3-July, S2-July, S1-July, S1-September, S2-August, and S3-November while Cluster 4 reported S1-October, S3-October, and S1-August. The SOM matrices showed clustered temporal significance. The isolation of cluster 1 showed that early sampling done at June was likely a consequence of hydrological inputs, sediment resuspension, or metal runoff. The transition of stations from Clusters 2 to 3 as the sampling advanced from May–June toward July–November indicated a shift in metal bioavailability and copepod community turnover. The spatial overlap of stations from different sampling months within the same SOM cluster, for example, S2-July and S1-September occurring in Cluster 3 could be that the stations shared consistent metal–copepod relationships irrespective of the specific month of sampling.

**Figure 5:**
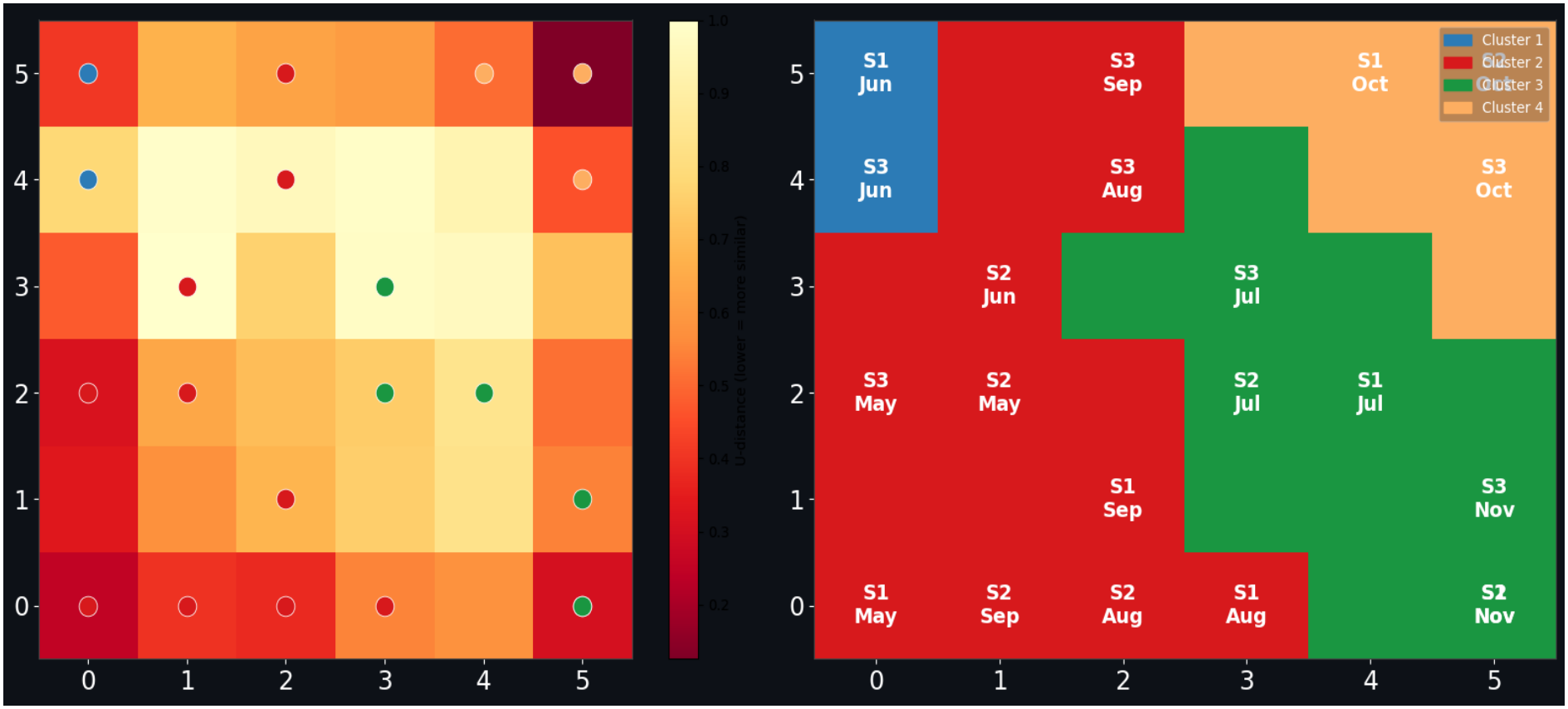
SOM U matrix topology and K-Cluster for copepod temporal community clusters

#### 3.3.2 Component Planes and Spatial Distribution of Heavy Metals Across the SOM

The component planes (Figure 6) described the intensity of each input variable revealing how individual metals and copepod orders are distributed. Fe component plane showed inverse spatial relationship with both copepod order planes (Calanoida and Cyclopoida), with elevated concentrations in the lower-left region corresponding with cluster 2 stations.

**Figure 6:**
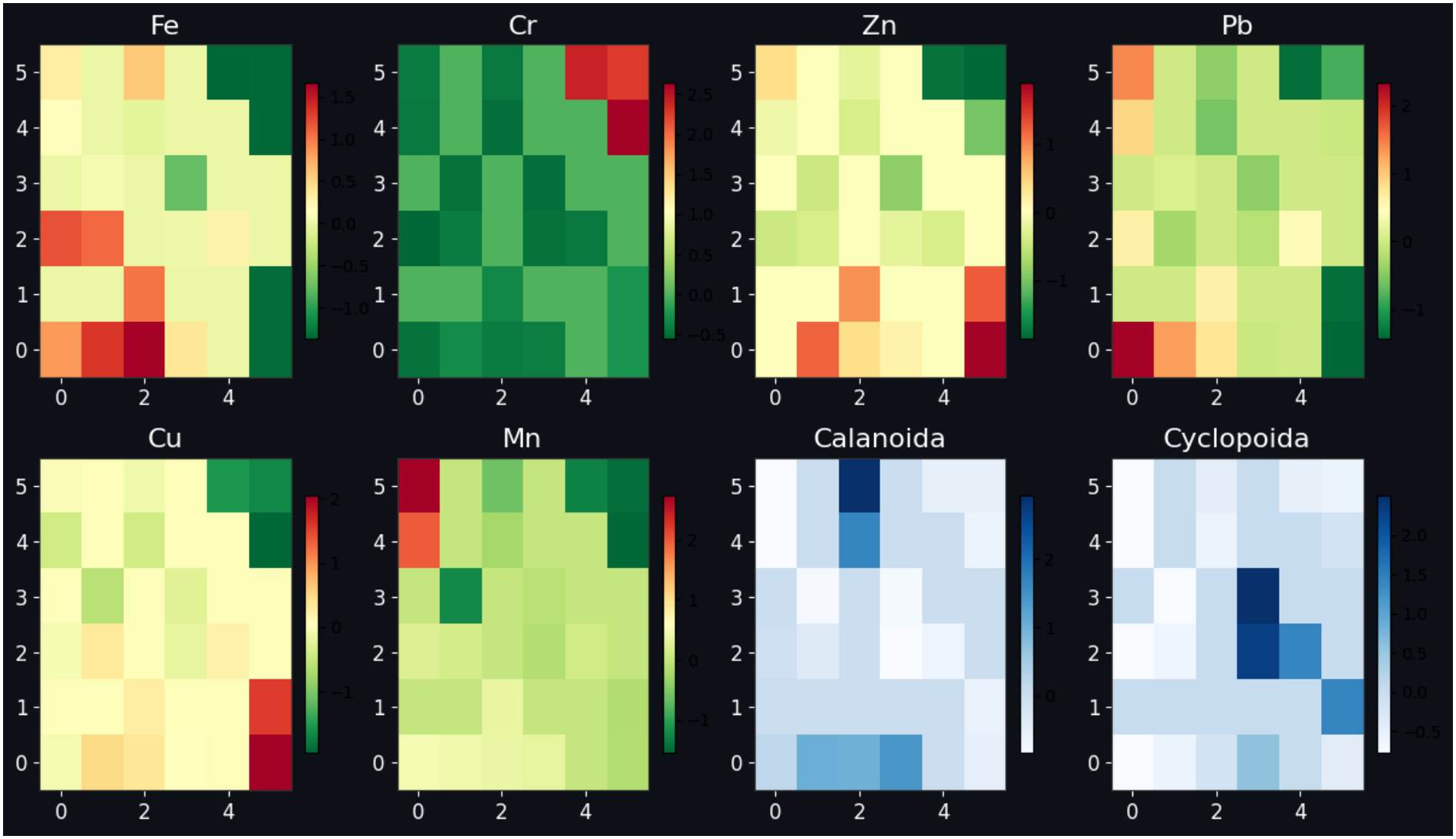
SOM Component planes showing heavy metal and copepod order distribution

Manganese (Mn) displayed a strikingly different distribution compared to Fe, with its highest values concentrated in the upper-left and upper-center nodes, regions occupied by Cluster 1 (S1-June, S3-June). Mn enrichment was spatially restricted to episodic or source-specific contamination of the early-months sampling at these stations. The co-elevation of Mn in the upper-left, alongside near-absence of copepod order abundances in the same region (visible in the Calanoida and Cyclopoida planes) is suggestive that Mn toxicity may have undiagnosed effects on the copepod populations. Chromium (Cr) showed a conspicuously different spatial distribution, with its highest values in the upper-right corner of the SOM region (Cluster 4: S1-October, S3-October, S1-August). Zinc (Zn), Lead (Pb), and Copper (Cu) all showed broadly similar component plane patterns, with their highest values distributed across the lower-center to left portions of the SOM, overlapping with Fe-enriched nodes. Pb and Cu showed moderate enrichment extending into the central SOM region (Cluster 3), while Zn’s highest values were more concentrated in the lower-center nodes (Cluster 2).

#### 3.3.4 Copepod Order Distributions and Metal Correspondence

The Calanoida component plane revealed concentrated abundance in the upper-center of the SOM, precisely Cluster 2 overlapping with Fe-enriched nodes (Figure 6). Calanoida abundance was absent or near-zero in the upper-left (Mn-enriched, Cluster 1) and upper-right (Cr-enriched, Cluster 4) regions. We proposed that the two most extreme metal conditions viz a viz early-season Mn enrichment and late-season Cr enrichment are both incompatible with sustained Calanoida populations. The localized concentration of Calanoida in the intermediate Fe zone rather than in the lowest-metal zone suggests that calanoid copepods may tolerate moderate metal levels but are excluded under contaminated conditions. Cyclopoida showed a different distribution, with its highest values concentrated in a narrow band in the center-right region of the SOM, corresponding to Cluster 3 stations (S2-July, S3-July, S1-July, S1-September). This distribution places peak Cyclopoida abundance in a zone characterized by moderate Zn and Cu levels but relatively lower Fe and Mn, suggesting that Cyclopoida may exhibit greater tolerance to Zn/Cu co-contamination than Calanoida.

### 3.4 Naïve Bayes analysis estimations

#### 3.4.1 Posterior Probability Estimation of Ecological Stress

The pollution pattern showing ecological stress is well presented in (Figure. 7). Four probabilistic score grades were used to ascertain the ecological stress classes; Community Collapse, High Diversity (Low Stress), Low Diversity (Acute Stress), and Moderate Diversity (Sub-lethal). The naïve bayes model demonstrated high classification confidence for a majority of stations with posterior probabilities of 0.91–1.00. Station S3 exhibited sustained Moderate Diversity class throughout Jun–Sep (posterior probability = 1.00), moving to Community Collapse by October (probability = 1.00), Station S1 displayed Low Diversity in May, August, and September, while shifting to Moderate Diversity from June–July. Station S2 showed the highest temporal variability, nodding between High Diversity in May, Moderate Diversity between July–September, and Community Collapse by November (probability = 1.00).

**Figure 7:**
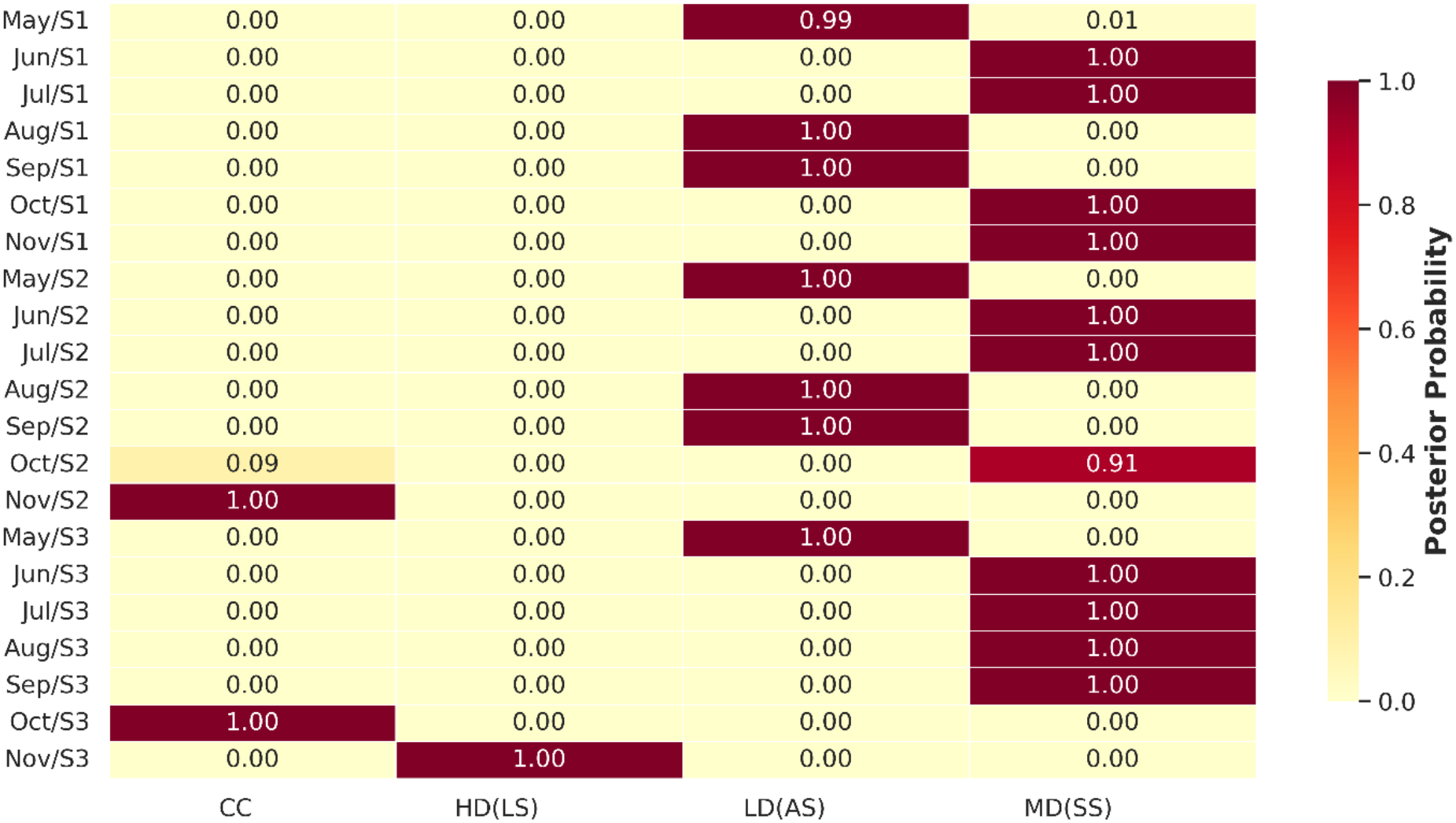
Posterior probability Heatmap showing predicted ecological stress classification. Note: CC = Community collapse, HD(LS) = High Diversity (Low Stress), LD(AS) = Low Diversity (Acute Stress), MD (SS) = Moderate Diversity (Sublethal stress).

#### 3.4.2 Spatio-temporal Distribution of Predicted Ecological Stress

Three distinct temporal zones were identified: (i) an early wet-period phase (May) dominated by Low Diversity (Acute Stress), (ii) mid recovery phase (Jun–Jul) characterised by Moderate Diversity (Sub-lethal), and (iii) a late deterioration phase (Aug–Nov) (Figure 8). The mid-season recovery to Moderate Diversity in June and July could also be the direct results of dilution and dispersion of heavy metal as the wet season progresses. The late-season (Aug–Nov) stations viz S1 showed persistent Low Diversity (Acute Stress), with S2 declining to Community Collapse, and S3 maintaining Moderate Diversity in September before collapsing in October.

**Figure 8:**
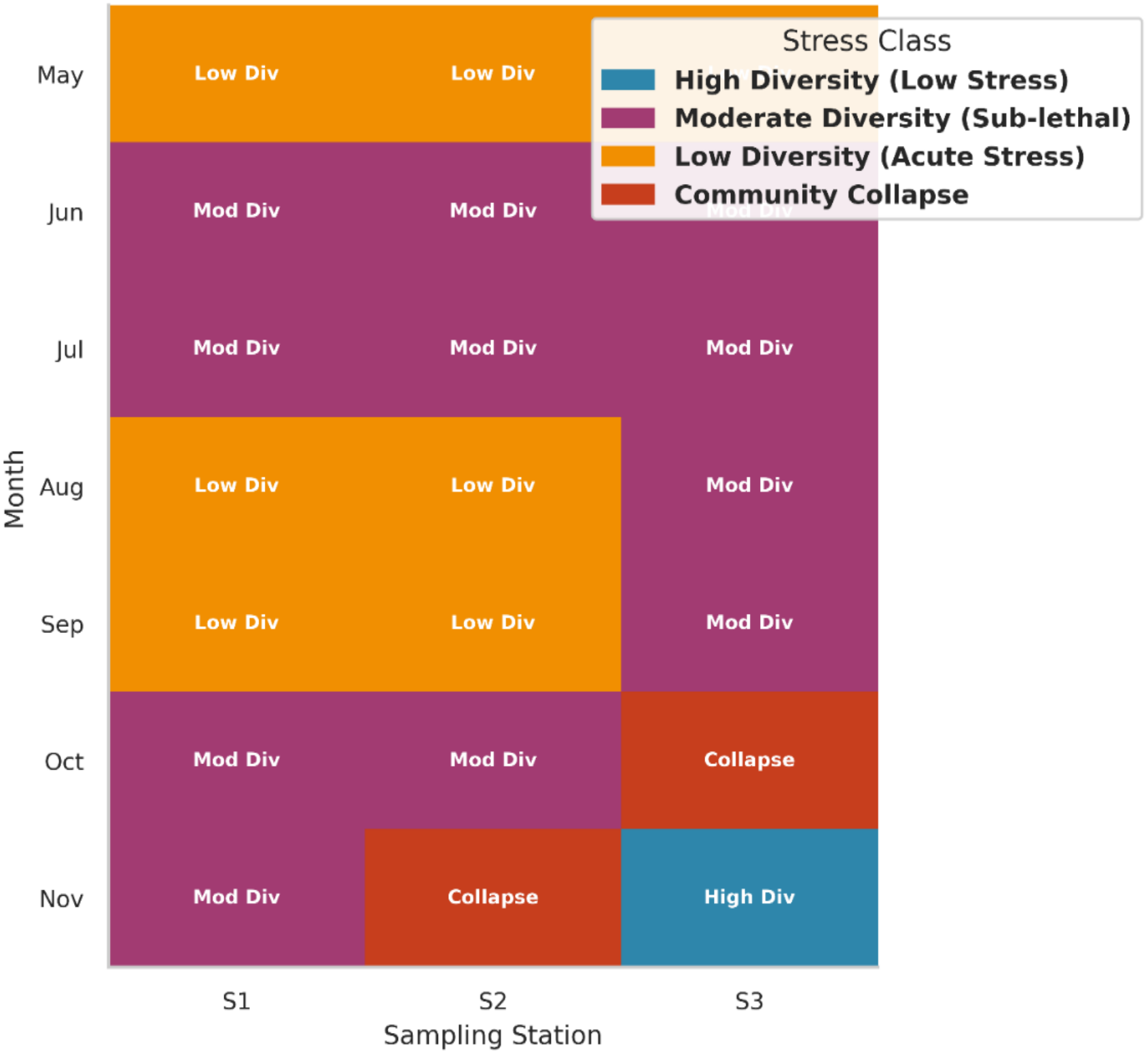
Spatiotemporal distribution of Naïve Bayes predicted ecological stress across stations

#### 3.4.3 Classification Performance of the Naïve Bayes Model

The confusion matrix (Figure 9) demonstrated that the GNB model achieved correct classification of 17 out of 21 observations on the full dataset, corresponding to an overall accuracy of 81.0%. Among the four ecological stress classes, the model achieved perfect classification of Low Diversity (6/6 correct) and near-perfect classification of Moderate Diversity (8/9 correct, with one observation misclassified as Community Collapse). High Diversity was identified with only 1/1, though this could be the result of the constrained class size rather than model limitation. The primary source of misclassification was the Community Collapse class, where three of five true Community Collapse observations were predicted as Moderate Diversity, indicating that the boundary between these two classes is proximate in the feature space.

**Figure 9:**
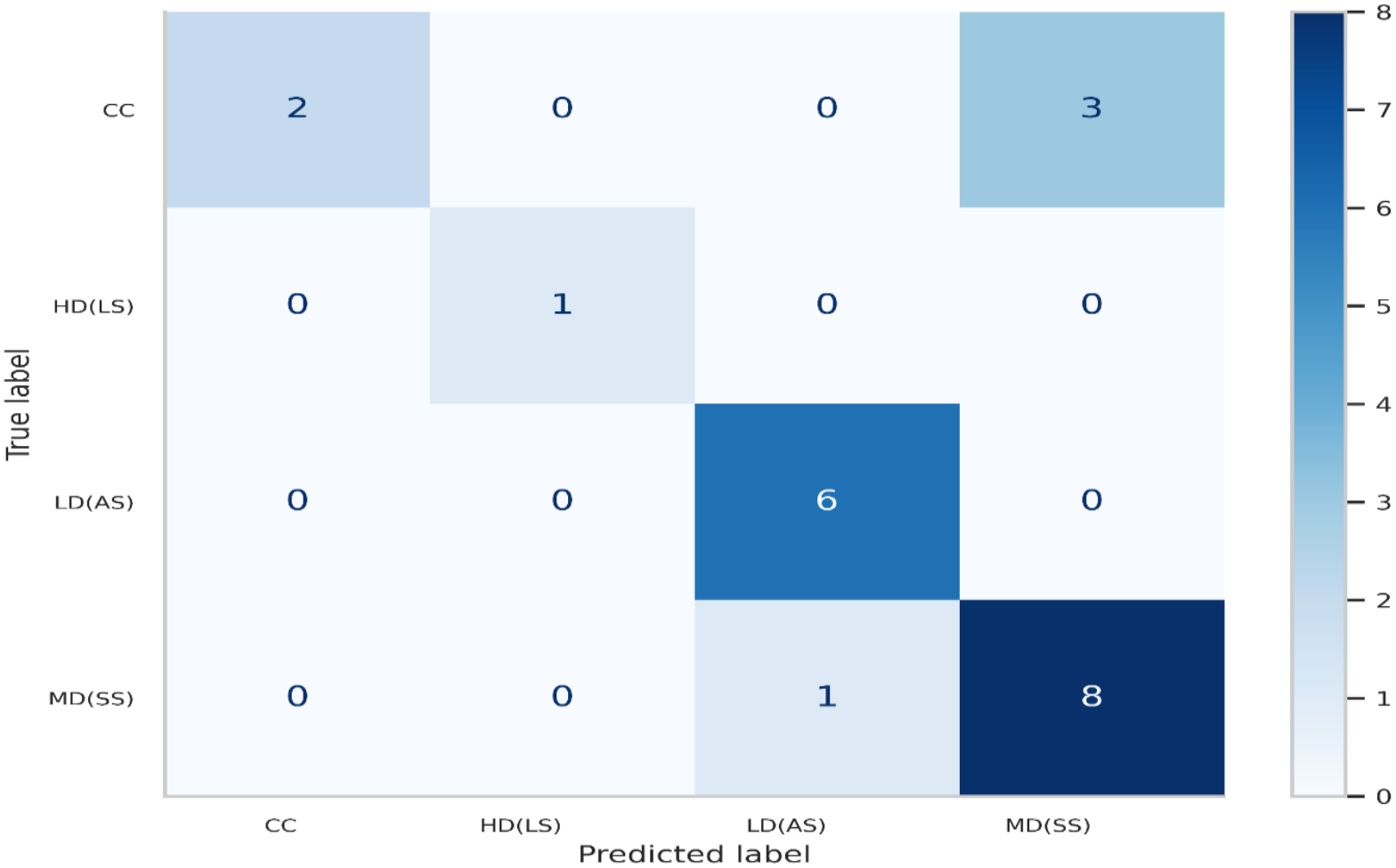
Confusion Matrix and Performance evaluation of Naïve Bayes Stress Classifier. Note: CC = Community collapse, HD(LS) = High Diversity (Low Stress), LD(AS) = Low Diversity (Acute Stress), MD (SS) = Moderate Diversity (Sublethal stress).

#### 3.4.4 Probabilistic Copepod Community Responses Along Heavy Metal Concentration

The posterior probability response curves along all six heavy metal concentration (Fig. 10) revealed different patterns of heavy metal class probability. Across all six metal gradients, the Moderate Diversity class (red line) dominated with near-constant posterior probability approaching 1.00 across most of the observed concentration range.

**Figure 10:**
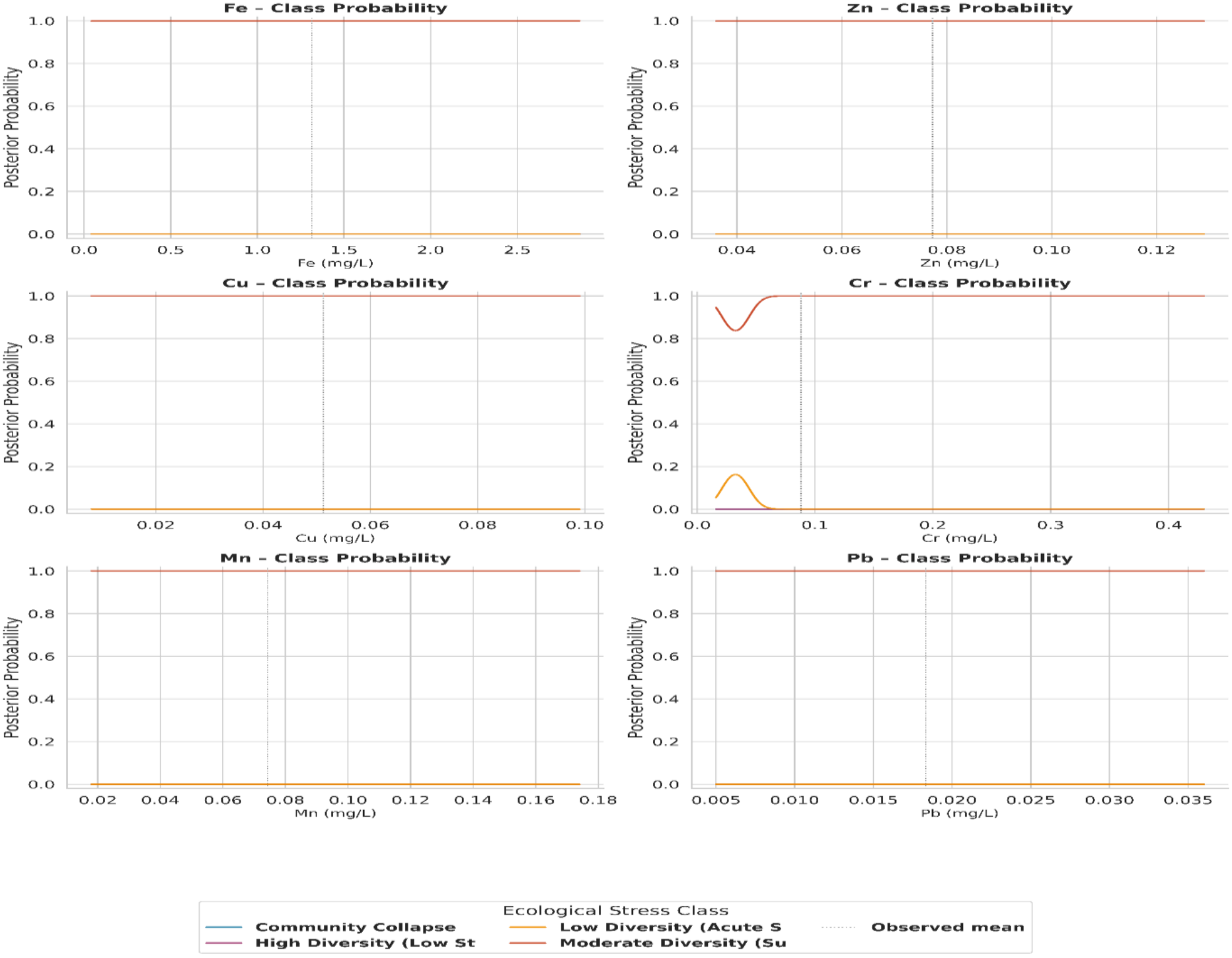
Probability response curves showing ecological class transitions across heavy metals

Hence, the sub-lethal stress is the aboriginal ecological state for copepod communities in the lake under current contamination levels. Chromium (Cr) gradient produced the most ecologically informative response pattern of all six heavy metals examined. At the lowest observed Cr concentrations (0–0.08 mg/L), the model predicted a finite probability of Community Collapse (∼0.10–0.92) and a brief curve in Low Diversity (Acute Stress) probability (∼0.12), before the Moderate Diversity class assumed complete dominance above 0.10 mg/L. This non-monotonic probability depiction of low Cr concentrations indicated that there might have been a complex stress-response relationship attributed to the effects of chromium on copepod. However, rapid convergence of the Moderate Diversity class probability to 1.00 above 0.10 mg/L Cr, with no subsequent increase in Community Collapse probability, indicates that these effects was not actualized by Cr alone. In contrast, Fe, Zn, Cu, Mn, and Pb produced essentially flat probability curves throughout their observed ranges, with Moderate Diversity maintaining dominance at 1.00 across all gradient values.

#### 3.4.5 Comparative Classification Performance: Gaussian Naïve Bayes, MLP, and SOM

The models comparison (Figure 11) revealed that the GNB model outperformed both the Multi-Layer Perceptron (MLP) and the SOM across all evaluative and cross-validation metrics. Under Leave-One-Out cross-validation, GNB achieved the highest accuracy of 71.4% (± 45.2%), compared to 57.1% for the SOM (± 49.5%) and 23.8% for MLP (± 42.6%). For the 5-fold cross-validation, GNB also achieved better accuracy 0.57 ± 0.23 and F1-macro 0.52, compared to MLP (accuracy = 0.44; F1-macro = 0.20) and SOM (accuracy = 0.62; F1-macro = 0.56). The SOM while outperforming MLP under 5-fold CV, however remained below GNB under LOO-CV.

**Figure 11:**
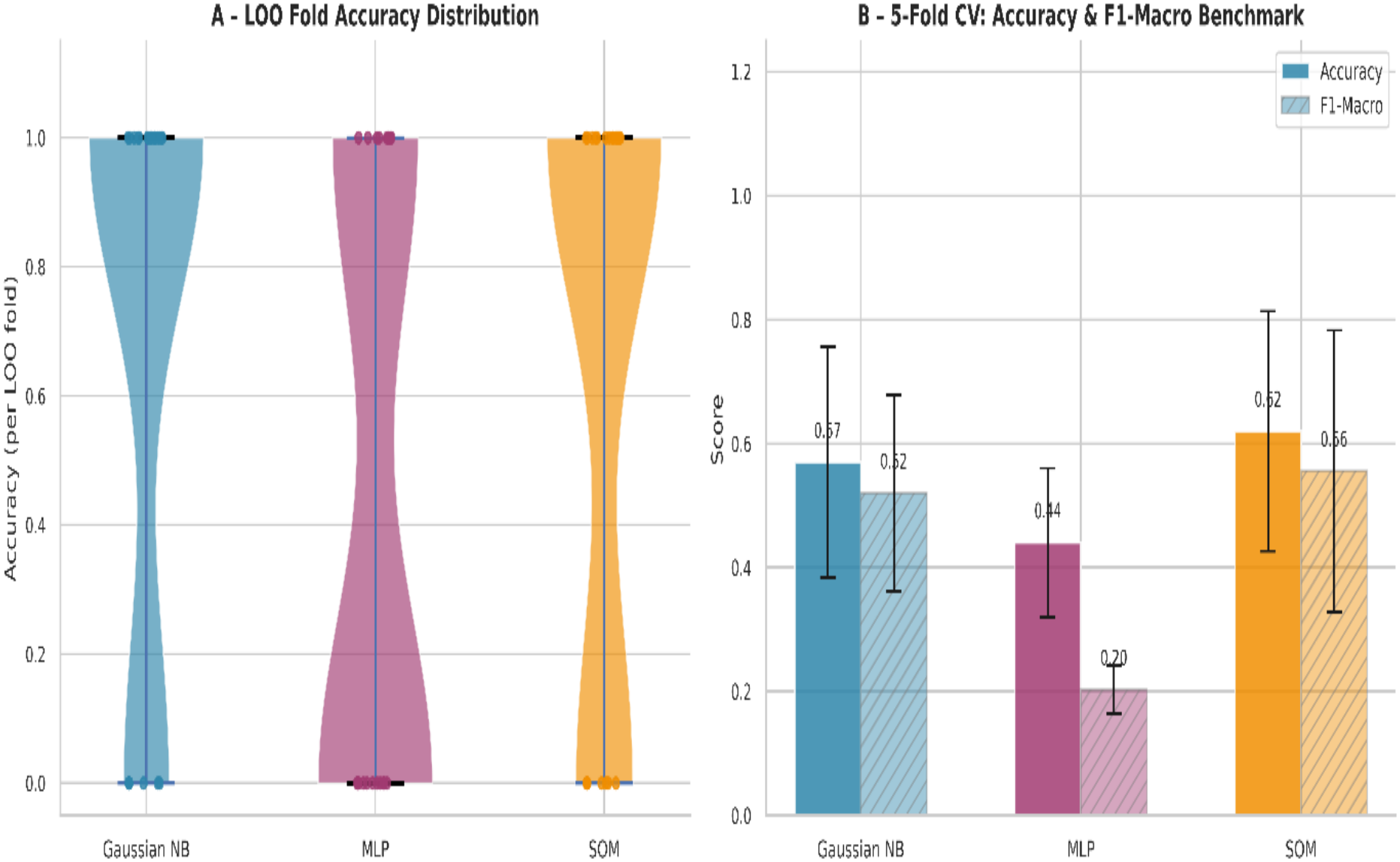
Comparative classification accuracy of Gaussian Naïve Bayes, MLP and SOM

## 4.1 Discussion

This study revealed an often overlooked gap between heavy metal contamination and copepod community structuring. The heavy metal contamination of the tropical lake studied is consistent with the findings of Utete and Fregene [58] and Adewumi and Laniyan [59] where anthropogenic inputs contaminate freshwater without adequate remediation infrastructure. The findings that the majority of measured heavy metals in surface water specifically Fe, Pb, Zn, Cu exceeded WHO permissible limits across all sampling stations is also corroborated by [58, 59, 60]. According to Utete and Fregene [59] the exceedance of heavy metals could be attributed to the lake’s location being in close proximity to urban areas, industrial and farming zones. The seasonal trajectory of Fe concentrations declining during the early wet season (May–June) aligned also with the findings of [59] who also attributed the temporal dynamics of heavy metals in lake Eleyele to rainfall reliant agro-industrial activity such as cassava and its processing, a notable activity common to the indigenes of Obazuwa community, which were seen during the study duration. Furthermore, the rising levels of heavy metals transitional months (August–September), and collapsing sharply in October–November could be a result of dilution followed by resuspension of the lake. The anomalous October spike in Chromium peaking precisely when most other metals declined warrants particular attention. However, this inverse relationship implies a distinct source or geochemical mechanism for Cr, possibly tied to sediment-bound Cr mobilisation under altered redox conditions [61]. Importantly, the spatial non-significance across stations (p > 0.05) for most metals, with the notable exception of Chromium, implies that contamination was not confined to point sources but broadly distributed across the lake.

The findings from the Heavy Metal Pollution Index (HPI), Heavy Metal Evaluation Index (HEI), and Degree of Contamination (CD) reported a moderately to highly contaminated lake ecosystem, with contamination severity ordered spatially as S1 > S2 > S3 and temporally concentrated in a majority of months. The HPI values recorded for all three stations (166.24– 199.73) place the lake firmly in the high pollution category (HPI > 100). This result agrees with findings by Hague et al., 2024 who reported close ranged values in Barnoi river to this study. According to [62] water samples with HPI greater than referenced values of 100 and 112 are unsuitable for drinking.

The HEI classification range in this study places the contamination verdict as bordering between medium and low contamination, however, the CD reported high pollution across stations and months. Moderate HEI values above the low contamination threshold of 10 was also reported by [62] The overall findings however contrasted with results obtained by [63], in Styr river (Low contamination). We therefore opined that, Obazuwa lake can be categorized as a moderate to high risk heavy metal contaminated lake, unsuitable for human consumption.

The studied copepod community was overwhelming dominated by Calanoids (93.4%), with the dominance relationship approaching a (13:1) ratio of Calanoida to Cyclopoida. This finding is consistent with [64] argument that cyclopoid predominance is a marker of heavily polluted or eutrophic conditions whereas increased calanoid abundance could indicate low trophic condition. Furthermore, comparatively low cyclopoid abundance in the lake implied that the lake has not yet crossed into complete community degradation characteristic of heavily polluted lakes. We however relied on the findings from our measured calanoid/cyclopoid ratio supported by [64] to categorize Obazuwa lake as an oligotrophic lake with increasing tendency to become mesotrophic rather than eutrophic. Also, temporal aggregation of copepod in August and September (representing over 71% of total individuals recorded) and near absence of copepods in June and July could be the direct result of over dilution of the lake by intense rains during this period. Peak copepod abundances in rainy months of September have also been identified by [65]. Direct metal loading from rainfall-transported runoff may also have physically disrupted feeding habits through turbulence and resuspension, leading to reduction in light and food availability.

The dominance of Family Diaptomidae (92.62%), and species such as Eudiaptomus gracilis (35.68%), Tropodiaptomus incognitus (26.97%), and Thermodiaptomus galebi (25.12%), also confirms the oligotrophic state of the lake. This also aligns with the findings by [66, 67, 68] who affirmed the occurrence of Calanoida species like Tropodiaptomus incognitus and Thermodiaptomus galebi as oligotrophic based copepod indicators.

The poor predictive performance of the MLP regressor (mean R² = −0.235 across copepod taxa) provided an ecologically meaningful finding. Negative R² values, indicated that the model performed relatively worse, and revealed that there were overlapping gaps in the predictors used for the study. We however agreed that heavy metal concentrations alone are insufficient to explain the observed variability in copepod family and order abundances. This obviously shifts the question of how heavy metals drive copepod abundances towards a much better question of, what the dominant unmeasured drivers are. This is something we would be looking at keenly in futuristic studies The MLP’s training-validation loss curves, also validated that the model did learn from the data but the learned signal was weak. In addition, despite the MLP’s predictive loss, the identification of Manganese (mean |SHAP| = 12.80) and Lead (mean |SHAP| = 7.40) as the dominant predictors, accounting for over 70% of the total mean absolute SHAP weight also needs more studying. The comparatively lower SHAP value for Fe despite it being the most numerically dominant metal in this study could be attributed to Fe’s ubiquity and relatively broader tolerance range in freshwater copepods, rendering it less biologically discriminating than Mn and Pb.

SOM analysis, provided a topology-based validation of the temporal and spatial heterogeneity identified. Similar studies utilizing SOM as a classification tool have been reported by [69, 70, 71, 72] The clustering of June stations (S1-June and S3-June) as an isolated early wet-season group (Cluster 1), characterised by elevated Manganese and near-absent copepod densities in the component planes, supports the interpretation that early-season metal loading driven by the first flush of seasonal runoff create a distinct ecochemical regime that transiently suppresses zooplankton colonisation. The concentration of Calanoida abundance in the intermediate Fe zone (Cluster 2 stations) rather than in the lowest-metal cluster suggests that calanoid copepods may occupy a tolerance window rather than being universally metal-sensitive.

Meanwhile, the concentration of Cyclopoida in the moderate Zn/Cu zone (Cluster 3) and their relative exclusion from Mn-enriched and Cr-enriched regions distinguishes both copepod orders by their differential metal sensitivity. This order-level differential response has not previously been documented using SOM topology in a West African lake context, and represents a novel contribution to the understanding of how metal mixtures shape zooplankton community structure. The finding that stations from different months co-occupied the same SOM clusters for example, S2-July and S1-September appearing together in Cluster 3 indicates that the metal–copepod relationship is described by ecochemical state than by calendar time Naïve Bayes performance advantage is particularly notable given the model’s simplicity relative to the MLP. Our findings reported the dominance of a moderate diversity stress state for Obazuwa lake. Management wise, continued heavy metal contamination could result in larger scale suppression of copepod diversity, probably crossing into community collapse state predicted for S2-November and S3-October with certainty (posterior probability = 1.00). The Chromium response curve, however exhibited a non-monotonic probability curve at low Cr concentrations before Moderate Diversity dominance at concentrations above 0.10 mg/L.

Rather than a simple dose-response relationship, the Cr gradient suggests a threshold effect possibly stating Cr’s dual role as a micronutrient at trace concentrations and a toxicant at elevated levels with the rapid aggregation to Moderate Diversity above 0.10 mg/L indicating that community-level Cr toxicity in this system is suppressed by the co-occurring environmental factors. This contrasts sharply with the flat probability curves of Fe, Zn, Cu, Mn, and Pb, implying that Cr is the only metal in this study exhibiting ecologically discriminating dose-response behaviour at the community level.

## Conclusion

This study contributes a rare integration of heavy metal contamination assessment, zooplankton community ecology, and comparative machine learning in a tropical lake, revealing an often overlooked gap between heavy metal contamination and copepod community structuring. The findings reported indicated that the community structure of the lake was moderately stressed, sometimes reaching to higher levels of ecological instability. However, temporal and spatial influences of heavy metallic ion contamination could be exacerbated by other prevailing environmental parameters absent in the study. Crucially, our application of a multi-integrative machine learning framework (Multilayer Perceptron, Self-Organizing Maps (SOM) and Gaussian Naïve Bayes (GNB)) advanced the knowledge of ecological state in tropical lakes and also the degree of explanatory power that heavy metals have as predictors of biological response. We intend to continue on monitoring these effects and would be incorporating other physicochemical co-variables, sediment metal analysis and eDNA based community profiling to resolve the unmeasured ecological drives identified by the machine learning analysis and to test whether the probabilistic ecological stress classification developed here can serve as transferable scalable bioassessment tool for comparably threatened urban freshwater ecosystems across Africa and globally.

## Acknowledgement

Special thanks goes to Prof. John Ovie Olomukoro for their contribution and continued support.

## Author contributions: CRediT

**Aideyan G.I:** Conceptualization, Software validation, Data Curation, Format Analysis, Investigation, Writing-Original draft preparation, Writing-Reviewing and Editing, Visualization, Project Administration, Funding Acquisition.

**Imoobe, T.O.T:** Supervision, Validation.

## Data Availability Statement

All raw and processed data supporting the findings of this study, including environmental variables, copepod exploratory data, analysis scripts (Python), are publicly available in the Mendeley Data repository at:

